# A temporally resolved analysis of *AtMYB41*-induced ectopic suberin formation reveals coordinated transcriptional, metabolic, and ultrastructural progression

**DOI:** 10.64898/2026.12.04.771505

**Authors:** Vijaya Kumar Reddy Vulavala, Archana Khadgi, Jhadeswar Murmu, Jazmin Jimenez, Richard Tillett, Juli Petereit, Patricia Santos, Owen Rowland, Dylan K Kosma

**Affiliations:** Department of Biochemistry, Molecular Biology and Biotechnology, University of Nevada, Reno, Nevada, 89557, USA; Biology Department, Brookhaven National Laboratory, Upton 11973, USA; Department of Biology and Institute of Biochemistry, Carleton University, Ottawa, Ontario, K1S 5B6, Canada; Nevada Bioinformatics Center, University of Nevada, Reno, NV 89557, USA; Department of Agriculture, Veterinary and Rangeland Sciences, University of Nevada, Reno, NV 89557, USA; Hitchcock Center for Chemical Ecology, University of Nevada, Reno, NV 89557, USA

**Keywords:** Agroinfiltration, *AtMYB41*, ectopic suberization, gene regulatory network, *Nicotiana benthamiana*, polyester monomers, R2R3-MYB transcription factor, suberin

## Abstract

Suberin is a protective plant biopolymer that regulates water transport and enhances resistance to biotic and abiotic stresses. Although the R2R3-MYB transcription factor AtMYB41 was the first regulator shown to induce ectopic suberin deposition, the sequence of events linking transcriptional activation to metabolite accumulation and polymer assembly remains poorly understood. Here, we used *Agrobacterium*-mediated transient expression of *AtMYB41* in *Nicotiana benthamiana* leaves as a synchronized system to follow ectopic suberin formation over time through integrated transcriptomic, metabolomic, and ultrastructural analyses. Transcriptome profiling revealed early activation of phenylpropanoid-associated pathways by 48 h post-infiltration (hpi), whereas many canonical aliphatic suberin biosynthetic genes reached their highest relative expression at 96 hpi. Suberin-associated polyester monomers began accumulating at 72 hpi, while transmission electron microscopy detected prominent suberin lamellae only at later stages, with well-defined structures evident by 144 hpi. Transmethylation of solvent-soluble lipid fractions released suberin-associated monomers from extractable esterified lipids, uncovering a previously unrecognized pool of soluble esterified lipid species that may represent intermediates in suberin biosynthesis or transport. Integrative regulatory network analyses further identified candidate transcriptional relationships linking AtMYB41 with genes involved in suberin, phenylpropanoid, and cuticle-associated pathways. Resolving the order of these transcriptional, metabolic, and ultrastructural changes highlights the value of this synchronized system for investigating suberin biosynthesis, precursor trafficking, and polymer assembly.

**Highlight:** A temporally resolved transient-expression system uncovers the sequence of transcriptional, metabolic, and ultrastructural events during ectopic suberin formation.

## Introduction

Suberin is an aliphatic-phenolic heteropolymer synthesized in many tissues of vascular plants, including seed coats, tree bark, periderms of mature roots and tubers, and endodermal cells of young roots (Ao *et al*., 2025; Kosma *et al*., 2025; Pollard *et al*., 2008; Schreiber, 2010; Serra and Geldner, 2022). It is also induced in response to environmental stresses such as high salinity and wounding, where it functions to restrict water loss and protect against biotic and abiotic stresses (Chen *et al*., 2025a; de Silva *et al*., 2021; Grünhofer *et al*., 2021; Schreiber *et al*., 2005). Through these diverse developmental and stress-induced roles, suberin functions as an important barrier that regulates tissue permeability while limiting water loss and pathogen invasion.

The molecular organization of suberin remains an area of active investigation. Its ester-linked constituents include long-chain and very-long-chain fatty acids (LCFAs and VLCFAs), ω-hydroxy fatty acids, α,ω-dicarboxylic acids, fatty alcohols, glycerol, and ferulic acid (Graça *et al*., 2015; Kosma *et al*., 2025). Suberin composition varies according to species, tissue, developmental context, and induction (Bernards, 2002; Graça *et al*., 2015; Wahrenburg *et al*., 2021). For example, suberin from the periderm of cork oak (Quercus suber) contains up to 35% (w/w) mid-chain epoxy fatty acids (Leite and Pereira, 2017). This compositional diversity reflects both the biochemical flexibility of suberin biosynthesis and the specialized functional requirements of different tissues and species.

Considerable progress has been made on elucidating the biochemical pathways underlying suberin biosynthesis, revealing a coordinated series of enzymatic reactions responsible for the production, transport, and assembly of suberin monomers into a biopolymer (Ao *et al*., 2025; Ju *et al*., 2025; Kosma *et al*., 2025; Serra and Geldner, 2022). The aliphatic domain is synthesized through fatty acid activation and elongation, followed by oxidative and reductive modifications that generate characteristic VLCFAs, ω-hydroxy fatty acids (ω-OH FAs), α,ω-dicarboxylic acids (DCAs), and primary alcohols (1-Alcs). These monomers are subsequently incorporated into glycerol- and ferulate-containing intermediates, exported across the plasma membrane by ATP-binding cassette G (ABCG) transporters and lipid transfer proteins (LTPs), and polymerized within the apoplast through the action of GDSL lipases and other cell wall-associated enzymes (Ao *et al*., 2025; Ju *et al*., 2025; Kosma *et al*., 2025; Serra and Geldner, 2022). Whereas the molecular components of suberin biosynthesis are now well characterized, much less is known about how they are coordinated during polymer formation.

Over the last dozen years, R2R3-MYB transcription factors (TFs) have been identified as key regulators of suberin deposition across diverse plant species (Hwang *et al*., 2025; Ju *et al*., 2025; Kosma *et al*., 2014; Legay *et al*., 2016; Molina *et al*., 2025; Zhang *et al*., 2025). Our earlier work demonstrated that *Arabidopsis thaliana MYB41 (AtMYB41)* is sufficient to activate the transcriptional and metabolic machinery required for the formation of chemically and ultrastructurally canonical suberin, albeit ectopically (Kosma *et al*., 2014). Subsequent studies in *Arabidopsis* showed that *AtMYB41* functions together with *AtMYB53*, *AtMYB92*, and *AtMYB93* to regulate endodermal suberization (Shukla *et al*., 2021). Similar roles have since been described in other species, including grapevine (Zhang *et al*., 2020). For example, *MdMYB93* regulates russeting-associated suberin deposition in apple fruit skin (Legay *et al*., 2016), whereas *StMYB74* and *StMYB102* contribute to wound-induced suberization in potato (Wahrenburg *et al*., 2021). In rice, the paralogues *OsMYB39a*, *OsMYB41*, *OsMYB92a*, and *OsMYB92b* act redundantly to regulate endodermal suberization and associated lignification, thereby contributing to ion homeostasis and salt tolerance (Chen *et al*., 2025b). Similarly, recent functional genetic and single-cell studies in tomato implicate orthologues including *SlMYB41* and *SlMYB92* in exodermal suberization and drought tolerance, together with coordinated regulation involving WRKY TFs (Jo *et al*., 2025). MYB TFs therefore appear to be broadly conserved regulators of suberin deposition, with individual family members taking on distinct roles across tissues, species, and environmental contexts.

Despite these advances, the temporal relationships linking *AtMYB41* expression with transcriptional reprogramming, metabolite accumulation, and polymer assembly remain unresolved. It remains unclear how transcriptional activation gives rise to monomer production, precursor assembly, and the later formation of mature suberin lamellae. Resolving this sequence requires a system in which the onset of the biosynthetic program can be synchronized and followed across molecular, biochemical, and ultrastructural levels. *Agrobacterium tumefaciens*-mediated transient expression is well suited to this purpose because transgene expression begins within a relatively narrow window across infiltrated leaf tissue. We therefore used transient expression of *AtMYB41* in *Nicotiana benthamiana* to follow ectopic suberin formation over time. We integrated transcriptomic, metabolomic, biochemical, ultrastructural, and regulatory network analyses to relate early changes in gene expression to polyester monomer accumulation and the later appearance of suberin lamellae. This synchronized transient-expression system also provides a tractable experimental platform for investigating the molecular mechanisms governing suberin biosynthesis, precursor trafficking, and polymer assembly.

## Materials and Methods

### Plant materials

*Nicotiana benthamiana* (*N. benthamiana*) seeds were sown in autoclaved PRO-MIX MPV potting mix (Premier Tech Horticulture, Rivière-du-Loup, QC, Canada) supplemented with 100 mL of 2 g L⁻¹ 20-20-20 water-soluble fertilizer. Plants were grown in a controlled-environment growth chamber maintained at 22 °C under a 16 h light/8 h dark photoperiod with a light intensity of 150–200 µmol m⁻² s⁻¹ and ambient relative humidity.

### Agroinfiltration assays

Plasmid construction and *Agrobacterium*-mediated transient expression assays were performed as previously described (Kosma *et al*., 2014). Briefly, *Agrobacterium tumefaciens* strain GV3101 harboring the *35S::AtMYB41* construct in the pMDC32 binary vector was used for transient expression. Four- to five-week-old *N. benthamiana* plants were used for all agroinfiltration assays. Leaf infiltrations were performed as described by Sparkes et al. (2006). Leaf tissue for transcriptomic, metabolomic, lignin, and transmission electron microscopy analyses was collected at the time points indicated for each experiment.

### Polyester, lipid, and lignin analyses

Polyester monomer analysis was performed using base-catalyzed depolymerization of ground, delipidated leaf tissue followed by gas chromatography with flame ionization detection (GC-FID) or mass spectrometry (GC-MS) (Jenkin and Molina, 2015). Released monomers were converted to methyl esters and derivatized to their corresponding trimethylsilyl ethers prior to GC-FID or GC-MS analysis. Suberin and cutin monomer pools were distinguished by comparison with empty-vector-infiltrated controls. Coumaric acid, 18:2 DCA, and 9(10),16-dihydroxyhexadecanoic acid (C16:0 diOH) were designated as cutin-specific, as these are characteristic of Arabidopsis leaf cutin and their levels were not elevated by *AtMYB41* expression. The suberin-associated pool was calculated as the net increase in the remaining aliphatic polyester monomers in *AtMYB41*-infiltrated plants relative to empty-vector controls; the cutin pool comprised the cutin-specific monomers together with the aliphatic monomers present in empty-vector controls.

Total solvent-soluble lipids were extracted using a modified Bligh and Dyer method (Beisson *et al*., 2012; Bligh and Dyer, 1959). Briefly, freshly harvested leaf tissue was immediately immersed in five volumes (relative to tissue fresh weight) of hot isopropanol (80 °C) and incubated for 15 min to quench metabolism. Three volumes of chloroform and 1.2 volumes of water were then added, and samples were incubated with shaking for 1 h. The organic phase was collected, and the remaining tissue was re-extracted with eight volumes of chloroform:methanol (2:1, v/v). Combined organic extracts were washed sequentially with two volumes of 1 M KCl followed by four volumes of water, dried under a stream of nitrogen gas, transmethylated as described above for polyester analysis, derivatized as trimethylsilyl ethers, and analyzed by GC-MS.

For lignin analyses, lyophilized leaf tissue was ground to a fine powder using a ball mill. Alcohol-insoluble residue (AIR) was prepared by sequential solvent extraction to remove soluble metabolites, pigments, proteins, lipids, and nucleic acids, followed by amylase treatment to remove starch. Acetyl bromide soluble lignin (ABSL) content and thioacidolysis-derived lignin monomer composition were determined from AIR as previously described (Foster *et al*., 2010). Lignin content is reported as percent acetyl bromide soluble lignin relative to the dry weight of the AIR material (Fukushima and Hatfield, 2004).

### RNA extraction and transcriptomic analyses

Total RNA was extracted from flash-frozen leaf tissue using Zymo’s Direct-zol™ RNA MiniPrep Kit which included an in-column DNase treatment according to the manufacturer’s instructions. RNA-seq library preparation and sequencing were performed at the Nevada Genomics Center, University of Nevada, Reno. Total RNA concentration was determined using a Qubit fluorometer with the High Sensitivity RNA Assay Kit, and RNA integrity was assessed using an Agilent 2100 Bioanalyzer with the RNA Nano chip. Strand-specific RNA-seq libraries were prepared using the Illumina TruSeq Stranded mRNA Library Preparation Kit. Library quality and fragment size distribution were evaluated using an Agilent 2100 Bioanalyzer with the DNA 7500 chip, and library concentrations were determined using a Qubit fluorometer with the High Sensitivity dsDNA Assay Kit. Libraries were pooled in equimolar amounts, and the final library pool was quantified by quantitative PCR before sequencing. Sequencing was performed on an Illumina NextSeq 500 platform using a High Output v2.5 reagent kit (150 cycles) in paired-end mode.

Raw sequencing reads were aligned to the *N. benthamiana* v1.01 reference genome available through the Sol Genomics Network (https://solgenomics.net/organism/Nicotiana_benthamiana/genome; Bombarely *et al*., 2012) using HISAT (Kim *et al*., 2015). Differential gene expression analysis was performed using DESeq2 in R. Unless otherwise indicated, genes with an absolute log₂ fold change (|log₂ FC|) ≥ 1 and a false discovery rate-adjusted *P* value (padj) ≤ 0.05 were considered differentially expressed (Love *et al*., 2014). KEGG pathway enrichment analysis on upregulated differentially expressed genes was performed using ShinyGO (https://bioinformatics.sdstate.edu/go/) for each pairwise comparison (Ge *et al*., 2020). Heatmaps were generated using TBtools with within gene normalization using Z-scores (Chen *et al*., 2020). Predicted AtMYB41 target genes were obtained from PlantTFDB (https://planttfdb.gao-lab.org/) and integrated with publicly available DAP-seq datasets (http://neomorph.salk.edu/dap_web/pages/index.php) and differential gene expression analyses from *AtMYB41*-expressing *N. benthamiana* to reconstruct TF interaction networks.

For semi-quantitative RT-PCR, first-strand cDNA was synthesized using SuperScript III Reverse Transcriptase (Invitrogen, Life Technologies) according to the manufacturer’s instructions. Primer sequences used for semi-quantitative RT-PCR are listed in Supplementary Table S1. Reference genes were selected based on Liu et al. (2012), with *EF1*α and *L23* used as internal controls for normalization of transcript abundance. Amplicons contained 5′ CACC sequences to facilitate directional cloning into the pENTR/D-TOPO vector for subsequent Sanger sequencing to confirm transcript identity and corresponding *N. benthamiana* gene IDs.

### Transmission electron microscopy (TEM)

Plant tissue samples were prepared for transmission electron microscopy (TEM) as described by Molina et al. (2009). Briefly, infiltrated leaf tissue was collected at the indicated post-infiltration time points, fixed, dehydrated, embedded, sectioned, and examined by TEM following the published protocol. A modified staining procedure was used to enhance the contrast of suberin lamellae, as described by Heumann (1990).

### Gene network reconstruction and visualization

Gene regulatory networks were reconstructed by integrating differentially expressed genes identified from the RNA-seq time course with predicted TF-promoter interactions obtained from PlantTFDB (https://planttfdb.gao-lab.org/), published DNA affinity purification sequencing (DAP-seq) datasets, and experimentally supported regulatory relationships reported in the literature. To integrate the Arabidopsis DAP-seq data into the gene network analyses, the closest *N. benthamiana* gene orthologues from the *AtMYB41*-agroinfiltrated *N. benthamiana* transcriptome were employed. Genes associated with suberin, phenylpropanoid, and cuticle biosynthesis were selected based on functional annotation and previously reported pathway assignments. Separate networks were generated for metabolic genes and TFs. Predicted direct regulatory relationships were assigned when promoter-binding evidence was supported by PlantTFDB or published DAP-seq data, whereas literature-supported regulatory relationships lacking direct binding evidence were classified separately. Differential expression status was incorporated into the network attributes to distinguish upregulated and downregulated genes. Networks were visualized using Cytoscape, with node shape used to distinguish TFs from metabolic genes and edge style used to distinguish predicted direct interactions from literature-supported relationships for which direct binding had not been established. Node positions were manually arranged to reflect the hierarchical regulatory structure of each network, with AtMYB41 at the apex, intermediate TFs in a central tier, and metabolic target genes displayed below. Node fill colors were manually assigned to reflect pathway association (suberin, phenylpropanoid, or cuticle) and, in Figure 10, to distinguish individual upstream TFs.

### Statistical analysis

All experiments were performed using independent biological replicates, with exact sample sizes indicated in the corresponding figure legends. Data are presented as means ± standard deviation (SD). Statistical analyses were performed using GraphPad Prism version 10.6.1 (GraphPad Software, San Diego, CA, USA), unless otherwise stated. Comparisons between *AtMYB41*-expressing and empty-vector control samples at individual time points were performed using multiple unpaired t-tests with Holm–Šídák correction for multiple comparisons. Total polyester accumulation across time was analyzed using ordinary two-way analysis of variance (ANOVA), followed by Šídák’s multiple-comparisons test comparing empty-vector and *AtMYB41* samples within each time point. ABSL content and thioacidolysis-derived lignin monomer abundance in AtMYB41- and empty-vector-infiltrated leaf tissue were compared at each time point using two-tailed Welch’s two-sample t-tests. The *ev* 72 hpi sample had only one usable replicate and was excluded from statistical comparison. Differences were considered statistically significant at P < 0.05. Linear regression was used to evaluate the relationship between total suberin-associated polyester monomer accumulation and time after infiltration, with goodness of fit expressed as the coefficient of determination (R²).

### Use of AI Tools

Portions of the data analysis, figure preparation, and manuscript preparation were assisted by Claude Sonnet 4.6 (Anthropic). Specific uses included: statistical analysis of ABSL and monolignol time-course data (Welch’s two-sample t-tests); GC-MS equivalent chain length analysis to assist peak identification; revision of manuscript figures, including heatmap construction and application of colorblind-accessible color schemes; and editing of manuscript language in the introduction, methods, and discussion. All outputs were reviewed and verified by the authors, who take full responsibility for the accuracy of the work.

## Results

### 3.1 Transient expression of *AtMYB41* synchronizes ectopic suberin formation in *N. benthamiana*

We first examined the temporal accumulation of *AtMYB41* transcripts and the induction of endogenous suberin-associated genes following Agrobacterium-mediated transient expression (Fig. 1). *AtMYB41* transcripts first became detectable at 48 hpi, were absent from empty-vector controls at all time points and remained detectable through 168 hpi (Fig. 1A). We next examined whether *AtMYB41* expression activated endogenous suberin-associated *N. benthamiana* genes. At 96 hpi, transient expression of *AtMYB41* increased the abundance of transcripts involved in multiple stages of suberin biosynthesis, including fatty acid hydroxylation (*CYP86A7* and *CYP86A2*), glycerol acylation (*GPAT5* and *GPAT7*), precursor export (*ABCG2*, *ABCG6*, and *ABCG16*), and polymer assembly (*GELP51* and *GELP38*; Fig. 1B). In contrast, these transcripts were weakly detected or undetectable in empty-vector controls, indicating activation of an endogenous suberin-associated transcriptional program in *N. benthamiana*.

**Fig. 1.**
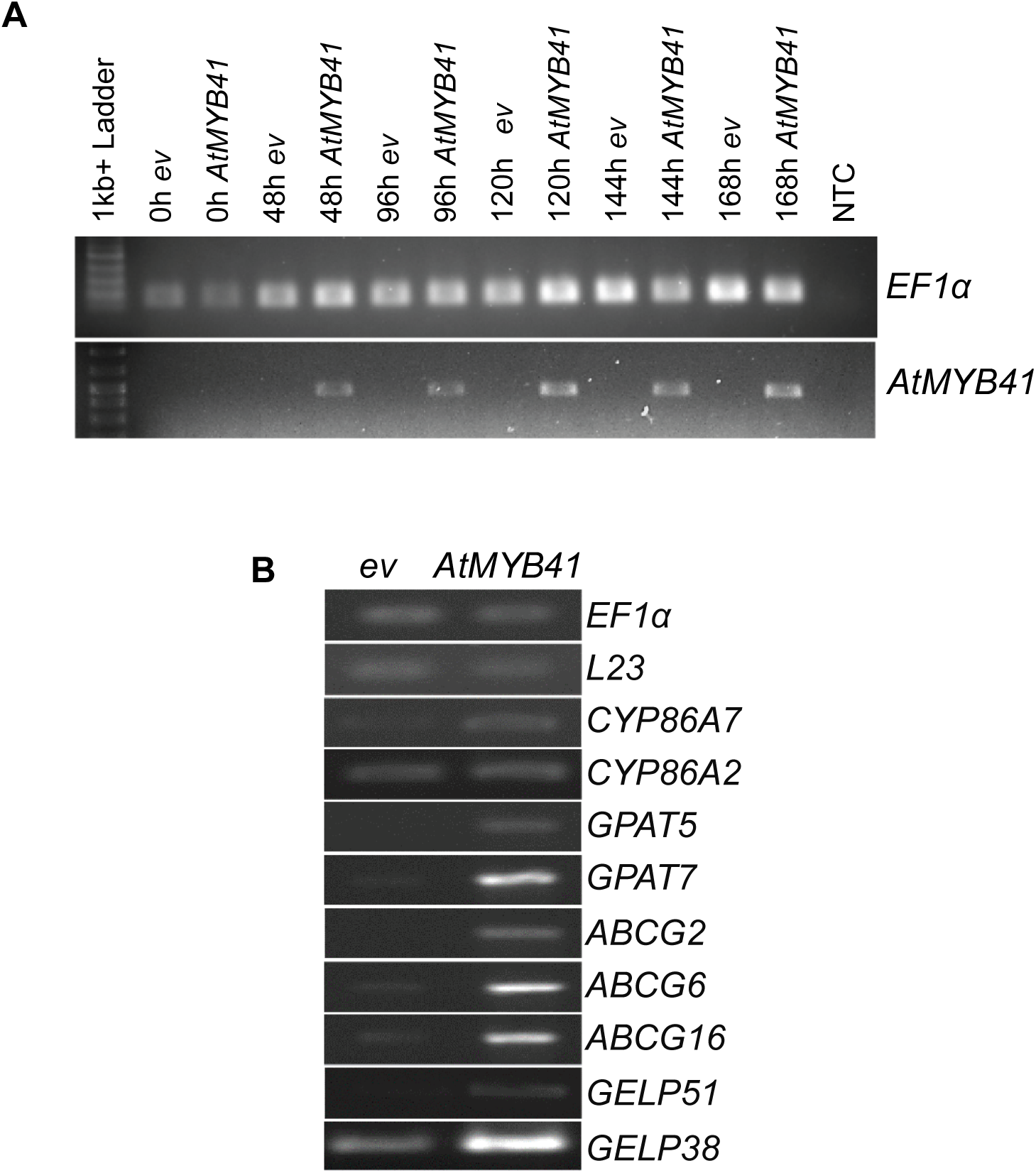
Establishment of a synchronized *AtMYB41* transient-expression system in *Nicotiana benthamiana*. (A) Time course of *AtMYB41* transcript accumulation following *Agrobacterium*-mediated transient expression. *AtMYB41* transcript accumulation was assessed by semi-quantitative RT-PCR using *EF1*α as the internal control. *ev* = empty-vector control; NTC = non-template control. (B) Semi-quantitative RT-PCR analysis of representative *N. benthamiana* orthologues associated with suberin biosynthesis at 96 h post-infiltration (hpi). Transient expression of *AtMYB41* increased transcript accumulation of genes involved in fatty acid hydroxylation (*CYP86A7* and *CYP86A2*), glycerol acylation (*GPAT5* and *GPAT7*), precursor export (*ABCG2*, *ABCG6*, and *ABCG16*), and polymer assembly (*GELP51* and *GELP38*) relative to empty-vector controls. *EF1*α and *L23* served as internal controls for panel B. Primer sequences and gene IDs can be found in Supplementary Table S1.

### 3.2 *AtMYB41* promotes progressive accumulation of suberin-associated polyester monomers

To determine whether AtMYB41-induced transcriptional activation was accompanied by polyester accumulation, depolymerized leaf polyester fractions from *AtMYB41*- and empty-vector-infiltrated leaves were analyzed throughout the post-infiltration time course. *AtMYB41* expression was accompanied by progressive accumulation of suberin-associated monomers beginning at 72 hpi and continuing through 144 hpi, whereas the cutin-associated monomer levels remained largely unchanged throughout the time course (Fig. 2A, B). Total suberin-associated monomers increased approximately linearly between 72 and 144 hpi (R² = 0.97) (Fig. 2B). The accumulation of suberin-associated monomers followed the initial detection of *AtMYB41* transcripts at 48 hpi (Fig. 1A), with increased expression of endogenous suberin-associated genes confirmed at 96 hpi (Fig. 1B).

**Fig. 2.**
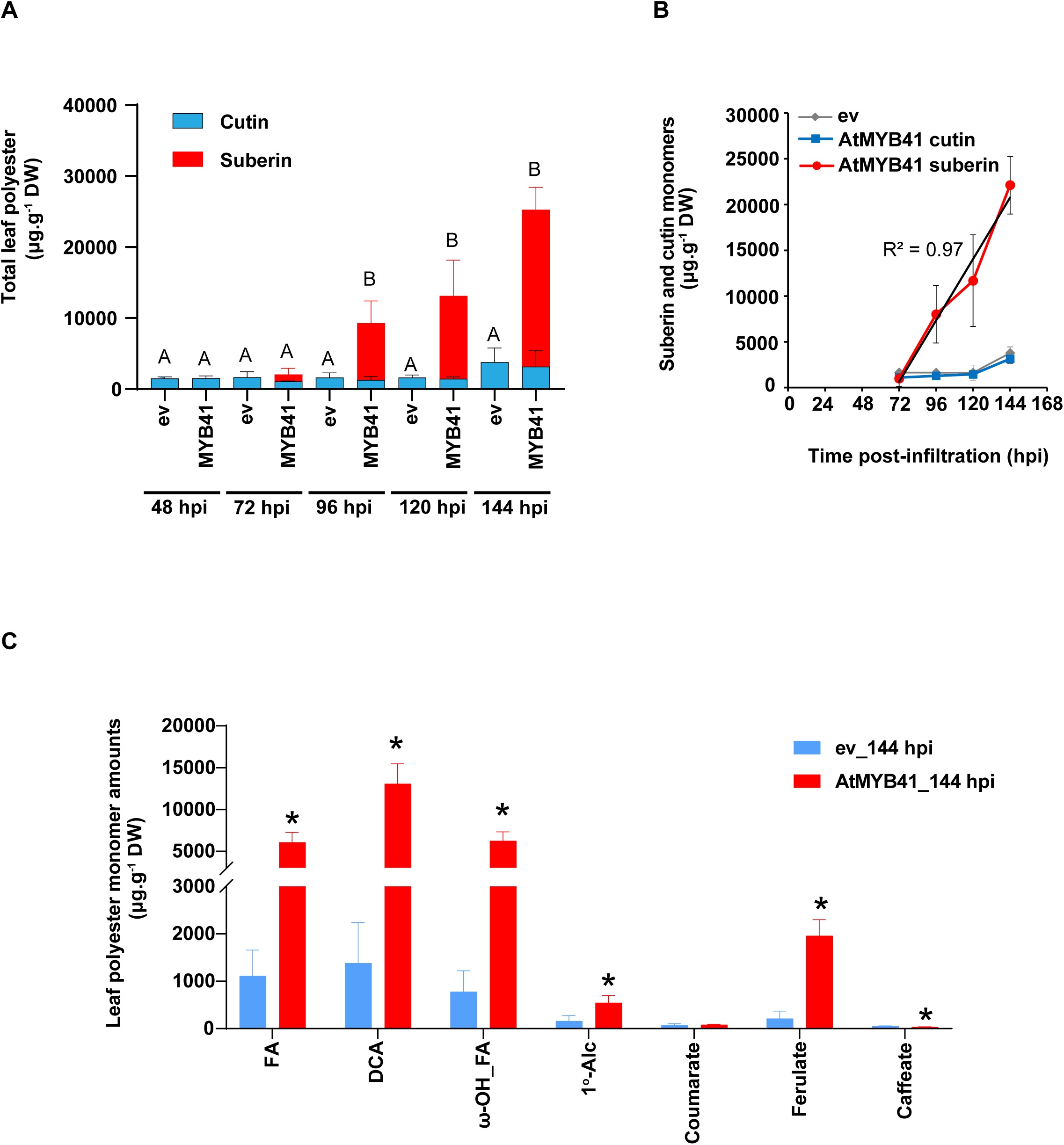
*AtMYB41* induces progressive accumulation of suberin-associated polyester monomers in *N. benthamiana* leaves. (A) Total cutin- and suberin-associated polyester monomer accumulation across the *Agrobacterium*-mediated, *AtMYB41* transient expression time course. Suberin-associated monomers began to accumulate from 72 h post-infiltration (hpi) and increased progressively through 144 hpi, whereas cutin-associated monomer levels remained comparatively unchanged. (B) Total suberin-associated monomer accumulation increased approximately linearly from 72 to 144 hpi in *AtMYB41*-expressing leaves (R² = 0.97), whereas cutin-associated monomer levels remained relatively stable compared with empty-vector controls. (C) Composition of total leaf polyester monomer types at 144 hpi in *AtMYB41*-expressing and empty-vector infiltrated leaves. ev, empty**-**vector. Data are presented as mean ± SD from three independent biological replicates. For total suberin-associated polyester monomers, differences between *AtMYB41*-expressing and empty-vector controls at individual time points were evaluated by two-way ANOVA followed by Šídák’s multiple-comparisons test. For individual monomer classes at 144 hpi (C), multiple unpaired t-tests with Holm–Šídák correction were performed. Asterisks in panel C indicate significant differences between treatments (adjusted *P* < 0.05).

Analysis of polyester composition demonstrated that *AtMYB41* expression promoted accumulation of a broad spectrum of canonical suberin-associated monomer types, including fatty acids (FAs), α,ω-dicarboxylic acids (DCAs), ω-hydroxy fatty acids (ω-OH FAs), primary alcohols, and ferulate. Monomer accumulation was greatest at 144 hpi, when total fatty acids increased more than fivefold, whereas DCAs, ω-hydroxy fatty acids, and primary alcohols each increased approximately ninefold, and ferulate increased approximately twentyfold relative to empty-vector controls (Fig. 2C, Supplementary Fig. S1). Detectable increases in several suberin-associated monomers, including DCAs, ω-hydroxy fatty acids, and ferulate, were already evident at 72 hpi and became more pronounced by 96 hpi (Supplementary Fig. S1). By 144 hpi, significant increases were observed in fatty acids, α,ω-dicarboxylic acids, ω-hydroxy fatty acids, primary alcohols, and ferulate, whereas caffeate abundance was significantly reduced relative to empty-vector controls (Fig. 2C; Supplementary Fig. S2).

### 3.3 *AtMYB41* promotes accumulation of soluble esterified suberin-associated lipid species

To determine whether transient *AtMYB41* expression also promotes the accumulation of a soluble esterified lipid pool associated with suberin formation, solvent-soluble lipid extracts from *AtMYB41*- and empty-vector-infiltrated leaves were analyzed by GC-MS at 144 hpi. Direct analysis of the solvent-soluble extracts did not detect appreciable free suberin-associated monomers. In contrast, transmethylation of the same solvent-soluble fraction released multiple suberin-type monomers. These compounds were absent or present only at trace levels in empty-vector controls (Fig. 3). The released monomers included long-chain fatty acids and very-long-chain fatty acids, α,ω-dicarboxylic acids, ω-hydroxy fatty acids, and primary alcohols. Prominent induced compounds included 16:0 and 18:1 dicarboxylic acids, 20:0-24:0 fatty acids, 20:0 ω-hydroxy fatty acid, and 20:0-24:0 primary alcohols. The transmethylation products recovered from the soluble lipid fraction closely correspond to the monomer classes detected in the depolymerized polyester fraction. This suggests that these esterified lipids may represent precursor pools, transport forms, or biosynthetic intermediates that accumulate during ectopic suberin formation. Their intact molecular identities, however, remain unresolved.

**Fig. 3.**
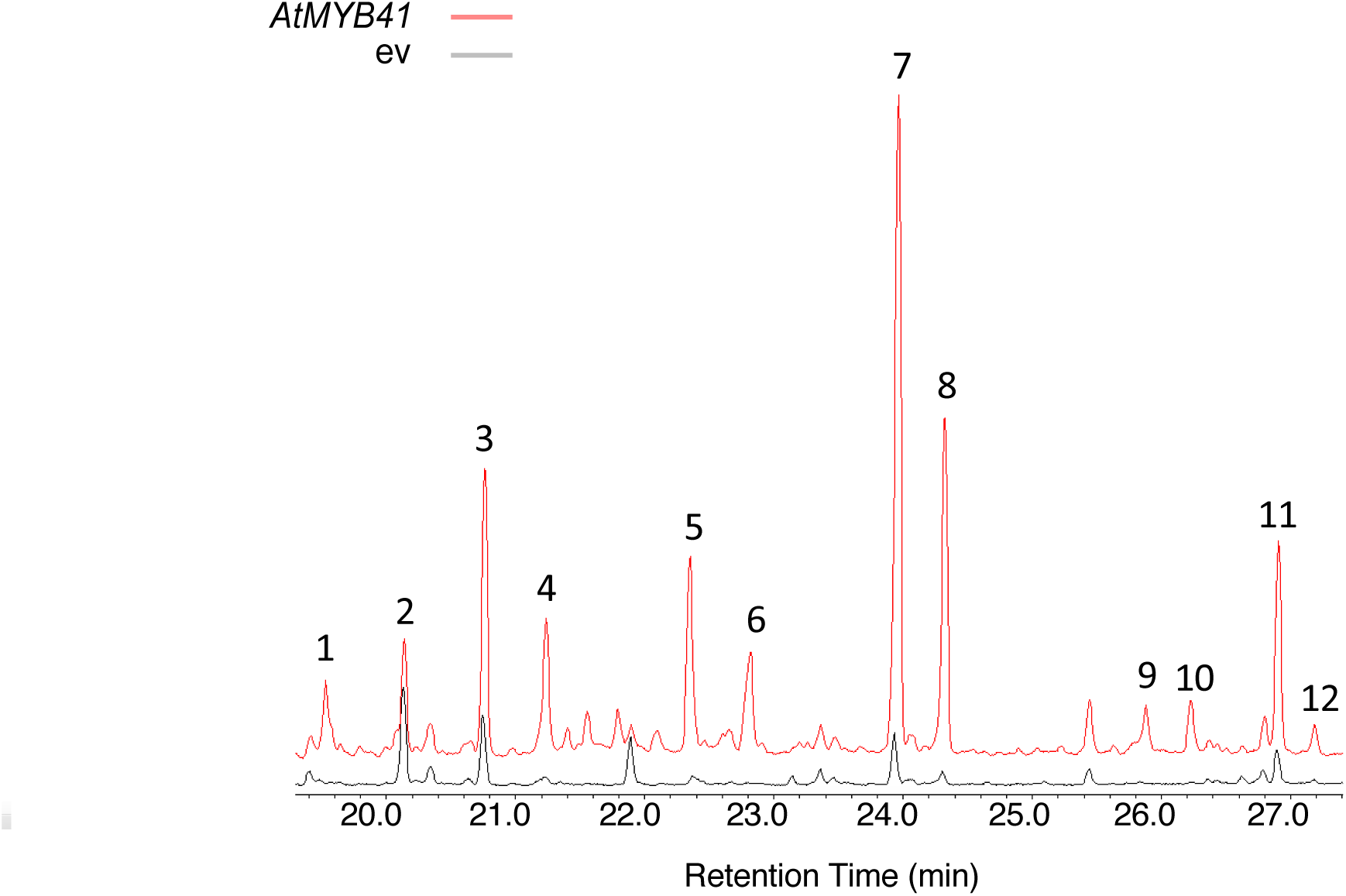
Transient expression of *AtMYB41* promotes the accumulation of solvent-soluble esterified suberin-associated lipid species in *N. benthamiana* leaves. Solvent-soluble lipids were extracted from *AtMYB41*-expressing and empty-vector (ev) infiltrated leaves at 144 h post-infiltration (hpi) using the Bligh and Dyer method. Direct GC-MS analysis of the unmodified organic extracts did not detect free suberin-associated monomers. Following transmethylation of the solvent-soluble lipid fraction, chromatograms from *AtMYB41*-expressing leaves showed multiple suberin-associated monomers that were absent or present only at trace levels in empty-vector controls, including α,ω-dicarboxylic acids (DCAs), ω-hydroxy fatty acids (ω-OH FAs), very-long-chain fatty acids (VLCFAs), and primary alcohols. Peaks were identified by comparison with authentic standards and mass spectral libraries. Numbered peaks correspond to the following compounds: (1) C16:0 α,ω-dicarboxylic acid; (2) *iso*-C20:0 fatty acid methyl ester; (3) C20:0 fatty acid methyl ester; (4) C20:0 primary alcohol; (5) C18:1 α,ω-dicarboxylic acid; (6) C18:0 α,ω-dicarboxylic acid; (7) C22:0 fatty acid methyl ester; (8) C22:0 primary alcohol; (9) C20:0 α,ω-dicarboxylic acid; (10) C20:0 ω-hydroxy fatty acid; (11) C24:0 fatty acid methyl ester; and (12) C24:0 primary alcohol.

### 3.4 Ectopic suberin lamellae develop following transient *AtMYB41* expression in *N. benthamiana* leaves

To visualize *in situ* suberin deposition at the ultrastructural level, transmission electron microscopy (TEM) was performed on *AtMYB41-* and empty-vector-infiltrated leaves collected at 72, 96, 120, and 144 hpi. No suberin lamellae were observed in empty-vector controls at any sampled time points. Likewise, *AtMYB41*-expressing leaves did not exhibit suberin lamellae at 72 or 96 hpi. Initial electron-dense lamellae were detected at 120 hpi, whereas more continuous and well-defined lamellar structures were observed by 144 hpi in *AtMYB41*-expressing leaves (Fig. 4). The appearance of suberin lamellae was preceded by the accumulation of suberin-associated polyester monomers (Fig. 2), whereas soluble esterified suberin-associated lipids were detected at 144 hpi (Fig. 3).

**Fig. 4.**
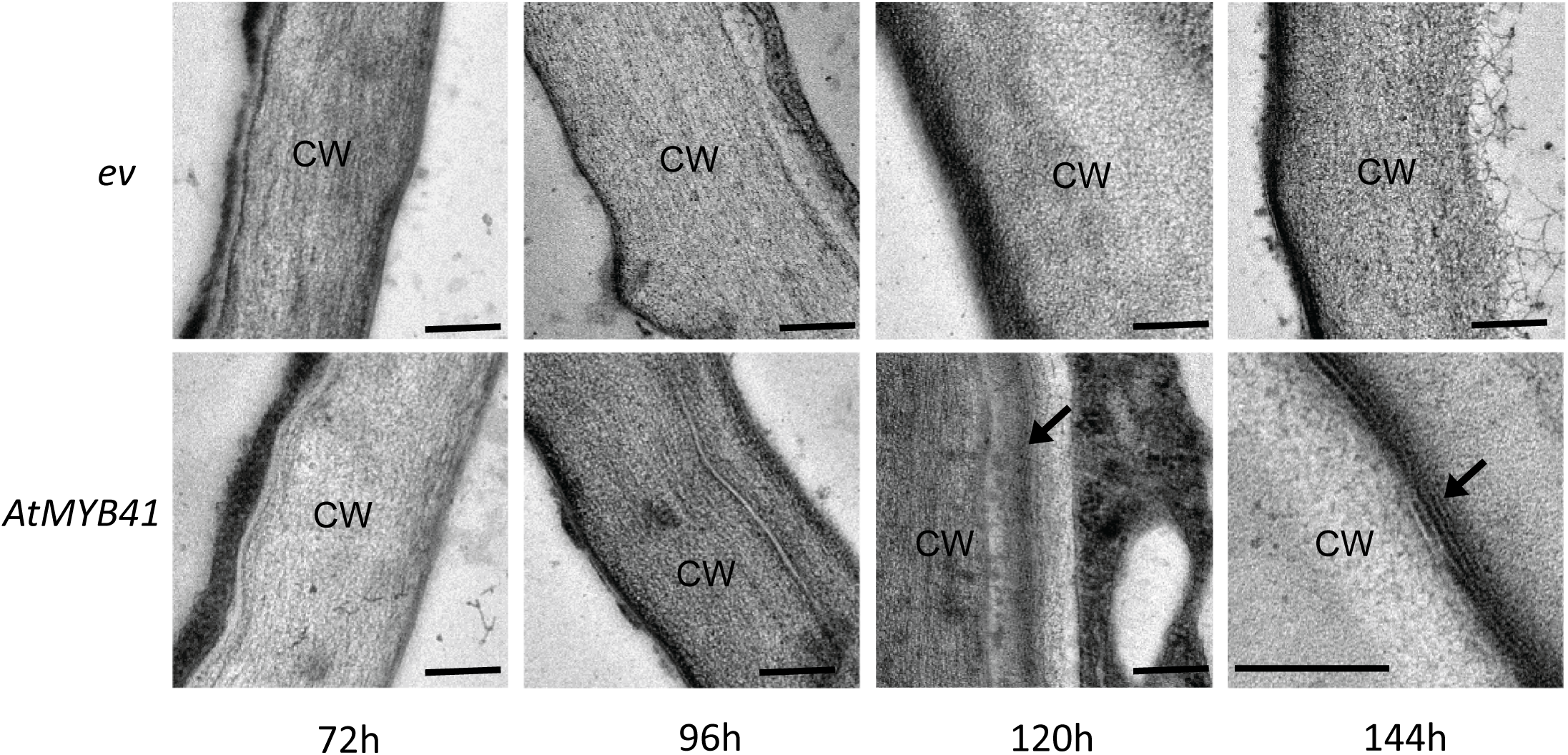
Transmission electron microscopy reveals progressive development of ectopic suberin lamellae following transient *AtMYB41* expression in *N. benthamiana*. Transmission electron micrographs of empty-vector (ev)- and *AtMYB41*-infiltrated leaves collected at 72, 96, 120, and 144 h post-infiltration (hpi). No suberin lamellae were observed in empty-vector controls or in *AtMYB41*-expressing leaves at 72 or 96 hpi. Initial electron-dense suberin lamellae were detected at 120 hpi (arrows), whereas more continuous and well-defined lamellae were observed at 144 hpi. CW, cell wall. Scale bars = 200 nm. Representative images from three independent biological replicates are shown.

### 3.5 *AtMYB41* promotes accumulation of aromatic wall-associated material

Because suberin formation involves both aliphatic and aromatic wall-associated components, we next examined whether *AtMYB41* also promotes accumulation of aromatic wall-associated materials during ectopic suberin formation. Aromatic wall-associated material was assessed using acetyl bromide soluble lignin (ABSL) analysis together with thioacidolysis-derived monomer profiling. ABSL content increased progressively in At*MYB41*-infiltrated leaves from 72 hpi onward and reached its maximal levels at 144 hpi relative to empty-vector controls (Fig. 5A). Thioacidolysis was used to quantify released guaiacyl (G) and syringyl (S) lignin-derived monomers (Fig. 5B, C). G-derived monomer abundance remained comparable between treatments through 96 hpi and showed a modest increase in AtMYB41-expressing leaves at later time points, with a significant difference at 144 hpi. S-derived monomer abundance was significantly higher in AtMYB41-expressing leaves at 48 hpi but remained comparable between treatments at subsequent time points (Fig. 5B, C). The ABSL and thioacidolysis analyses indicate progressive accumulation of aromatic wall-associated material during ectopic suberin formation.

**Fig. 5.**
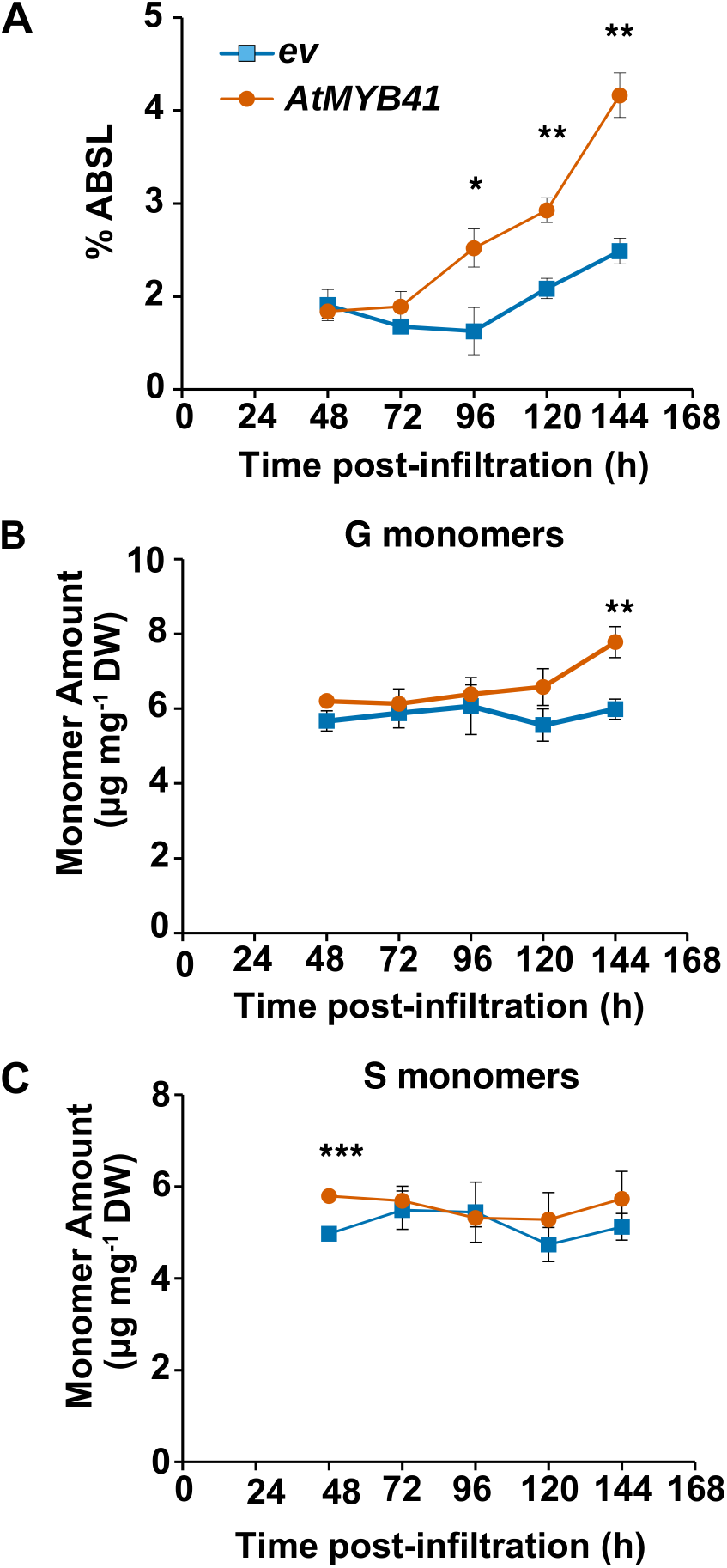
Transient expression of *AtMYB41* promotes accumulation of aromatic wall-associated material in *N. benthamiana* leaves. Acetyl bromide soluble lignin (ABSL) content and thioacidolysis-derived lignin monomers were analyzed in *AtMYB41*-expressing and empty-vector (ev)-infiltrated leaves throughout the post-infiltration time course. (A) ABSL content (% AIR dry weight) increased progressively from 72 hpi onward and reached its highest level at 144 hpi in *AtMYB41*-expressing leaves. (B) Guaiacyl (G) lignin-derived monomers released by thioacidolysis from leaf residues. G-derived monomer abundance showed a modest increase at the later stages of the time course in *AtMYB41*-expressing leaves, with a significant difference at 144 hpi. (C) Syringyl (S) lignin-derived monomers released by thioacidolysis from leaf residues. S-derived monomer abundance was significantly higher in *AtMYB41*-expressing leaves at 48 hpi but remained comparable between treatments at subsequent time points. AIR, alcohol-insoluble residue. Data are presented as mean ± SD from 3–4 independent biological replicates, except for the 72 hpi empty-vector ABSL measurement (panel A), which represents a single biological replicate and was excluded from statistical comparison. Statistical comparisons at each time point were performed using Welch’s two-sample t-test (two-tailed); * *P* < 0.05, ** *P* < 0.01, *** *P* < 0.001.

### 3.6 *AtMYB41* triggers extensive transcriptional reprogramming during ectopic suberin formation

We performed RNA sequencing of *AtMYB41*-agroinfiltrated *N. benthamiana* leaves at 0, 48, and 96 h post-infiltration (hpi). Variance stabilized transformed RNA-seq read counts for the *AtMYB41* transgene and associated vector sequences are provided in Supplementary Table S2. The 0 hpi samples were used as the baseline because the *AtMYB41* transcript was not detectable at this time point. Principal component analysis (PCA) revealed clear separation of transcriptomes among the three sampling time points, with tight clustering of biological replicates within each group, indicating distinct transcriptional states at each stage of the experiment (Fig. 6A).

**Fig. 6.**
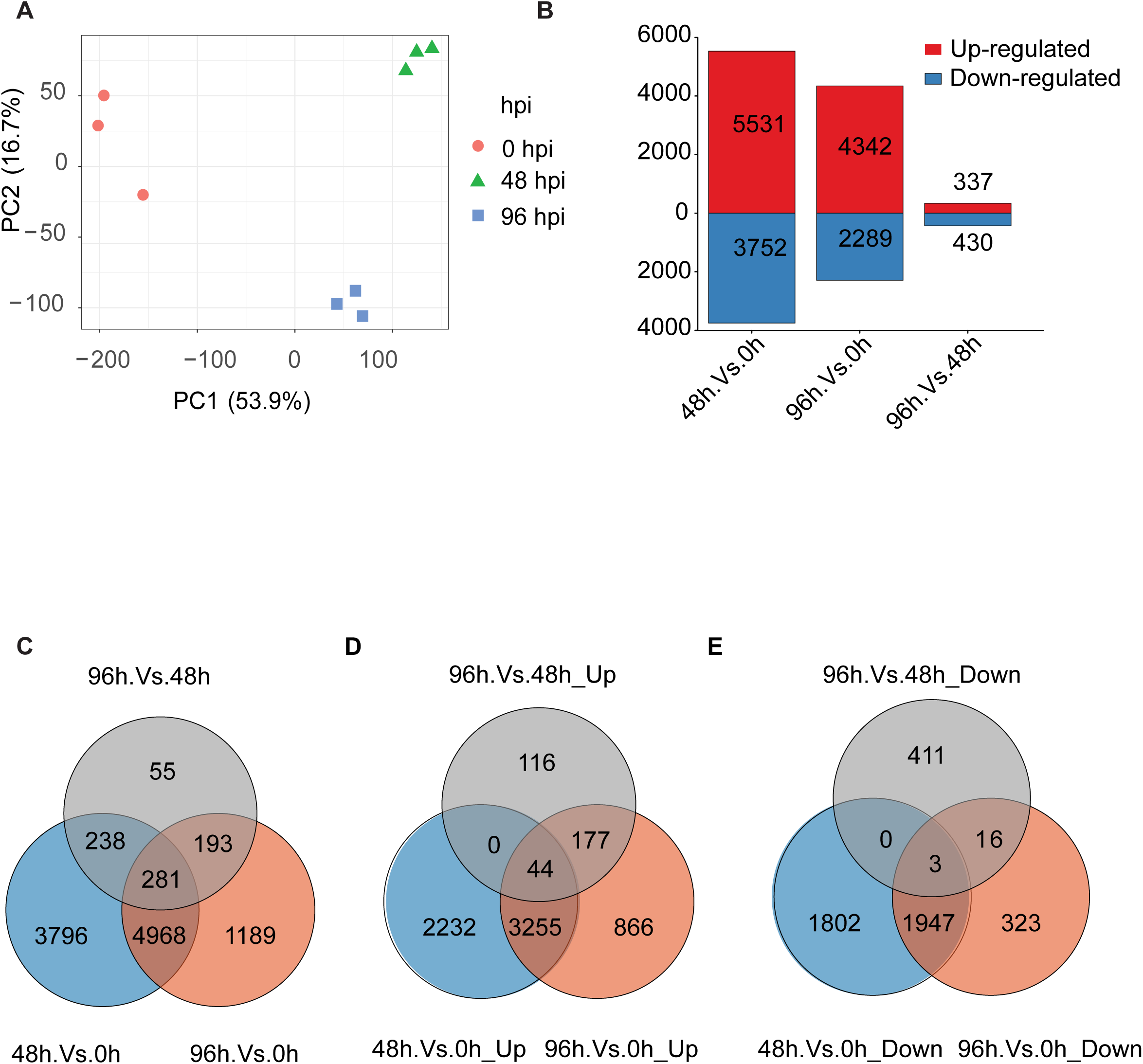
Transcriptomic reprogramming following transient expression of *AtMYB41* in *N. benthamiana* leaves. (A) Principal component analysis (PCA) of transcriptomes from *AtMYB41*-infiltrated leaves collected at 0, 48, and 96 h post-infiltration (hpi), showing separation among the three sampling time points and clustering of biological replicates within each group (n=3). (B) Numbers of upregulated and downregulated differentially expressed genes (DEGs) identified in the 48 hpi versus 0 hpi, 96 hpi versus 0 hpi, and 96 hpi versus 48 hpi comparisons. (C) Venn diagram showing shared and unique DEGs, including both upregulated and downregulated genes, among the three pairwise comparisons. (D) Venn diagram showing shared and unique upregulated DEGs among the three pairwise comparisons. (E) Venn diagram showing shared and unique downregulated DEGs among the three pairwise comparisons. DEGs were identified using thresholds of |log_2_ fold change| ≥ 1 and adjusted *P* value (padj) ≤ 0.05.

By 48 hpi, 9,283 differentially expressed genes (DEGs) were identified relative to 0 hpi, of which 3,796 DEGs were distinct to this time point (Fig. 6B, C). This represented approximately 15% of the 61,328 annotated gene models in the *N. benthamiana* v1.01 genome assembly. By 96 hpi, 6,631 DEGs were detected relative to 0 hpi, of which 1,189 were unique, whereas only 767 genes were differentially expressed between the 48 and 96 hpi transcriptomes (Fig. 6B, C; Supplementary Table S3). Among the 5,531 genes upregulated at 48 hpi (relative to 0 hpi), 3,299 remained upregulated at 96 hpi, whereas 2,232 and 866 genes were uniquely upregulated at 48 and 96 hpi, respectively (Fig. 6D). A similar pattern was observed for downregulated genes, with 1,950 DEGs shared between the two time points and 1,802 and 323 uniquely downregulated genes at 48 and 96 hpi, respectively (Fig. 6E). Most transcriptional changes occurred within the first 48 hpi, with comparatively few additional genes becoming differentially expressed between 48 and 96 hpi.

### 3.7 KEGG pathway enrichment analysis reveals a temporal progression from early defense-associated pathways to suberin-related lipid metabolism

KEGG pathway enrichment analysis was performed using upregulated differentially expressed genes (DEGs) from each pairwise time-point comparison (log fold change ≥ 1; adjusted *P* value ≤ 0.05). At 48 hpi, upregulated genes were enriched in plant-pathogen interaction, flavonoid biosynthesis, DNA replication, N-glycan biosynthesis, fatty acid metabolism, phenylpropanoid biosynthesis, and secondary metabolite biosynthesis (Fig. 7A). In the absence of time-matched empty-vector transcriptomic controls, enrichment of plant-pathogen interaction and related defense pathways likely reflects, at least in part, the transcriptional response to Agrobacterium-mediated infiltration, whereas enrichment of phenylpropanoid and fatty acid metabolic pathways points to early activation of processes linked to suberin biosynthesis. When the 96 hpi transcriptome was compared directly with the 0 hpi baseline, enriched pathways included fatty acid metabolism, phenylpropanoid biosynthesis, cutin, suberin, and wax biosynthesis, fatty acid biosynthesis, phenylalanine metabolism, flavonoid biosynthesis, and related metabolic processes (Fig. 7B). In the 96 hpi versus 48 hpi comparison, the enriched pathways were more narrowly focused on cutin, suberin, and wax biosynthesis and on secondary metabolite biosynthesis (Fig. 7C).

**Fig. 7.**
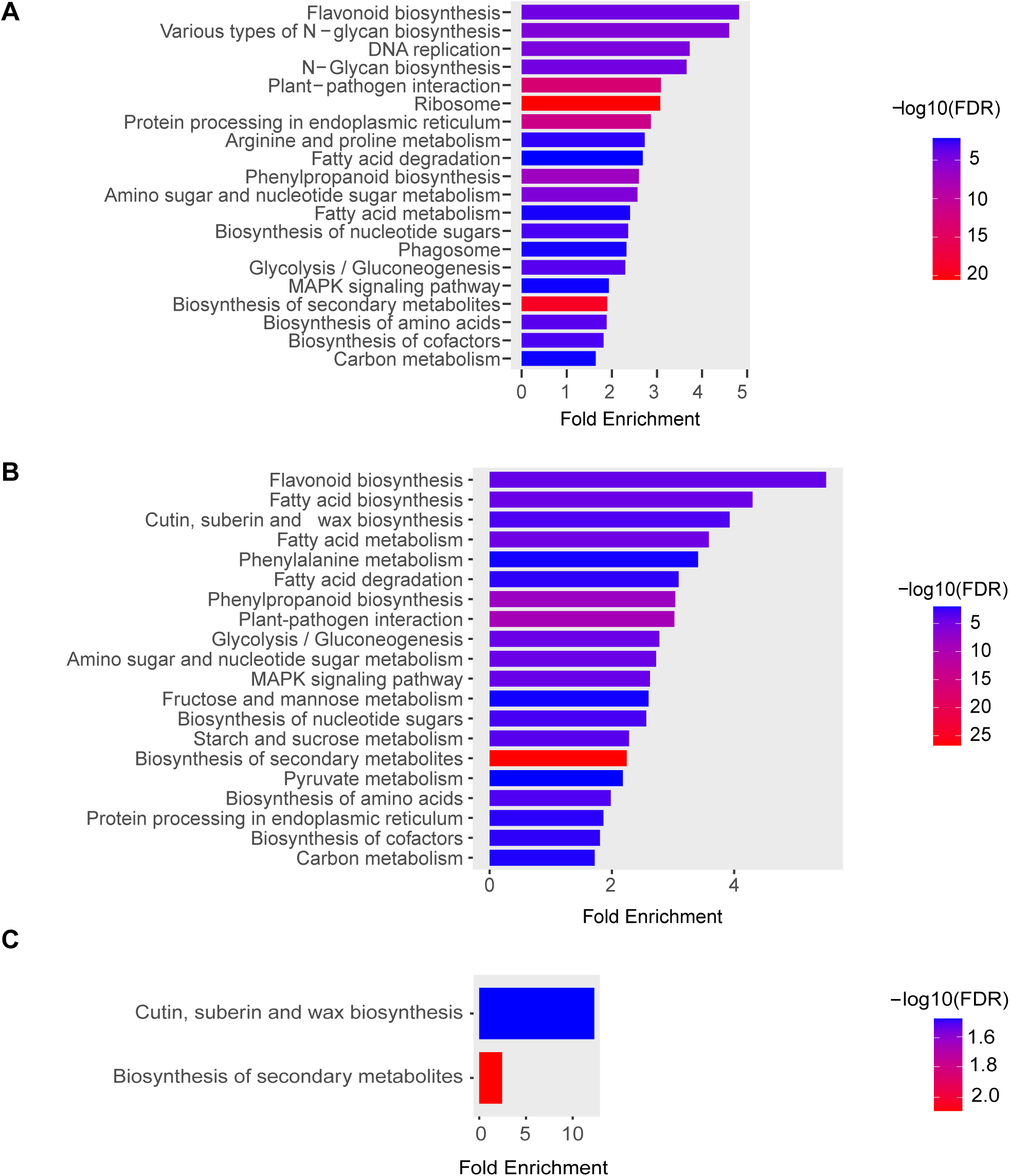
KEGG pathway enrichment analysis reveals a temporal progression in biological pathways following transient *AtMYB41* expression in *N. benthamiana* leaves. (A) KEGG pathway enrichment analysis of upregulated differentially expressed genes (DEGs) in the 48 h post-infiltration (hpi) versus 0 hpi comparison revealed enrichment of pathways associated with plant-pathogen interaction, phenylpropanoid biosynthesis, flavonoid biosynthesis, fatty acid metabolism, and secondary metabolite biosynthesis. (B) KEGG pathway enrichment analysis of upregulated DEGs in the 96 hpi versus 0 hpi comparison revealed enrichment of pathways associated with fatty acid metabolism, phenylpropanoid biosynthesis, cutin, suberin and wax biosynthesis, flavonoid biosynthesis, and related lipid metabolic processes. (C) KEGG pathway enrichment analysis of upregulated DEGs in the 96 hpi versus 48 hpi comparison revealed enrichment of cutin, suberin and wax biosynthesis and biosynthesis of secondary metabolites. Upregulated DEGs were selected using thresholds of log_2_ fold change ≥ 1 and adjusted *P* value (padj) ≤ 0.05. KEGG pathway enrichment analysis was performed using ShinyGO. Bar colors represent −log_10_-transformed false discovery rate (FDR) values for pathway enrichment, with higher values indicating greater statistical significance.

### 3.8 Temporal expression patterns distinguish early phenylpropanoid-associated and later suberin-associated gene expression profiles

To identify the genes underlying the pathway-level changes described above, normalized transcript abundance of *N. benthamiana* orthologues of known *Arabidopsis* phenylpropanoid, suberin, and associated regulatory genes was visualized by a clustered heatmap. Genes involved in phenylpropanoid metabolism exhibited rapid increases in transcript abundance, with many transcripts showing elevated expression by 48 hpi and remaining highly abundant through 96 hpi (Fig. 8A). These included members of the *PAL*, *4CL*, *C4H*, *C3H*, *HCT*, *COMT*, *CCoAOMT*, *PRX*, and *LAC* gene families, which participate in biosynthesis of aromatic precursors required for lignin and suberin formation (Chen *et al*., 2025b; Ninkuu *et al*., 2025; Serra and Geldner, 2022). Notably, several CCoAOMT, 4CL, C4H, and PAL homologues exhibited elevated relative expression by 48 hpi (Fig. 8A). Heatmap analysis of regulatory genes revealed a similar temporal pattern, with several regulators previously associated with phenylpropanoid metabolism exhibiting their highest transcript abundance at 48 hpi (Fig. 8B). These regulators included *MYB4*, *MYB15*, *MYB20*, *MYB32*, *MYB43*, and *MYB75* (Hwang *et al*., 2025; Zhang *et al*., 2025).

**Fig. 8.**
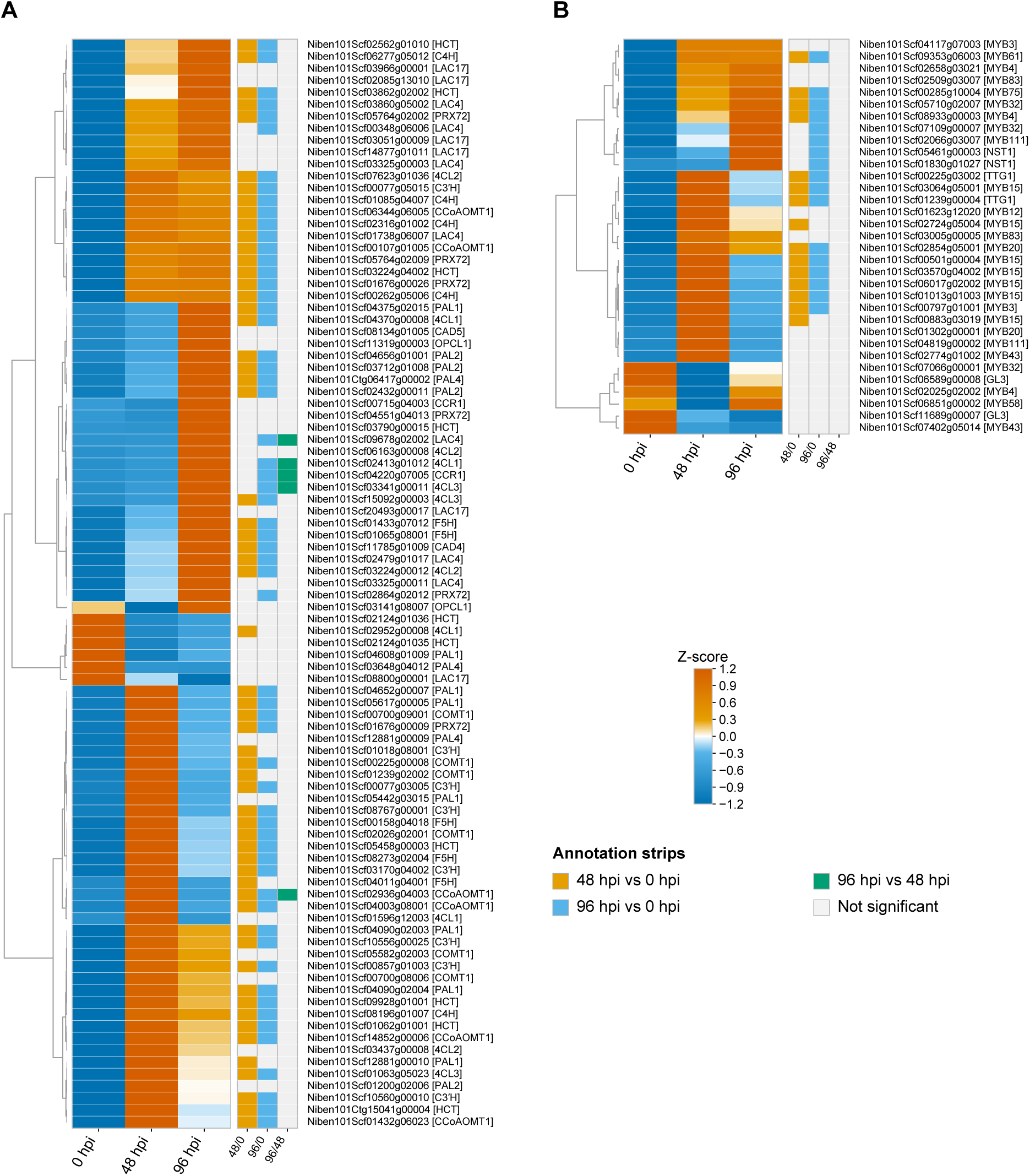
Heatmaps showing the temporal expression patterns of phenylpropanoid/lignin-associated biosynthetic genes and transcription factors following transient expression of *AtMYB41 in N. benthamiana* leaves. (A) Relative transcript abundance (row-wise Z-scores) of *N. benthamiana* orthologues of *Arabidopsis* phenylpropanoid- and lignin-associated biosynthetic genes at 0, 48, and 96 h post-infiltration (hpi). Many members of the *PAL*, *4CL*, *C4H*, C3′H, *HCT*, *COMT*, *CCoAOMT*, *LAC*, and *PRX* gene families exhibited relative expression at 48 hpi, with distinct expression patterns at 96 hpi. (B) Relative transcript abundance (row-wise Z-scores) of transcription factors previously implicated in phenylpropanoid metabolism and lignin biosynthesis. Rows are ordered by hierarchical clustering (Ward linkage, Euclidean distance). Annotation strips to the right of each heatmap indicate significant differential expression in pairwise comparisons: orange, 48 hpi versus 0 hpi; sky blue, 96 hpi versus 0 hpi; green, 96 hpi versus 48 hpi; light gray, not significant. Differentially expressed genes (DEGs) were identified using thresholds of |log₂ fold change| ≥ 1 and adjusted *P* value (padj) ≤ 0.05. Blue, lower relative expression; orange–vermilion, higher relative expression.

These temporal expression patterns were further supported by quantitative differential expression analyses, with numerous phenylpropanoid-associated genes exhibiting significant differential expression across the transcriptomic comparisons (Supplementary Table S4).

In contrast, many canonical suberin biosynthetic genes exhibited greater transcript abundance at 96 hpi than at 48 hpi (Fig. 9A). Strongly induced transcripts included orthologues of the KCS, CYP86, FAR, GELP, ABCG, and GPAT gene families, which encode proteins involved in very-long-chain fatty acid elongation, oxidation, reduction, glycerol acylation, precursor transport, and polymer assembly during suberin biosynthesis (Beisson *et al*., 2007; Domergue *et al*., 2010; Panikashvili *et al*., 2010; Serra and Geldner, 2022). Several TFs previously implicated in suberin regulation also maintained high transcript abundance through 96 hpi (Fig. 9B). These included *ANAC058*, *MYB36*, *MYB52*, *MYB68*, *MYB92*, *MYB93*, and *MYB102* (Kosma *et al*., 2014; Shukla *et al*., 2021; Wahrenburg *et al*., 2021).

**Fig. 9.**
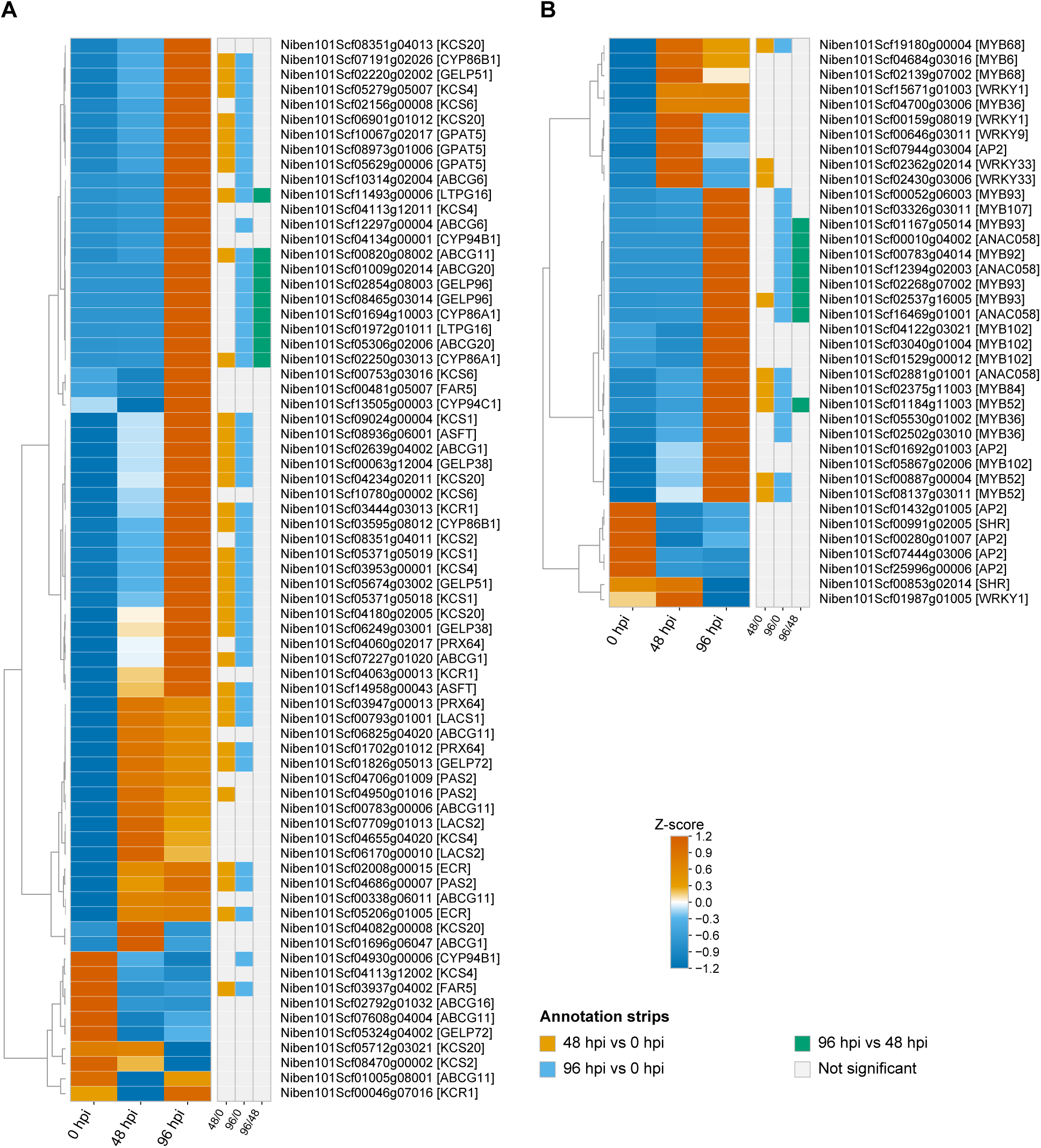
Heatmaps showing the temporal expression patterns of suberin-associated biosynthetic genes and transcription factors following transient expression of *AtMYB41* in *N. benthamiana* leaves. (A) Relative transcript abundance (row-wise Z-scores) of *N. benthamiana* orthologues of *Arabidopsis* suberin-associated biosynthetic genes at 0, 48, and 96 h post-infiltration (hpi). Many genes involved in very-long-chain fatty acid elongation, ω-hydroxylation, glycerolipid assembly, lipid transport, feruloyl transfer, and extracellular polymer assembly exhibited elevated relative expression, particularly at 96 hpi. (B) Relative transcript abundance (row-wise Z-scores) of transcription factors previously associated with suberin biosynthesis and regulation. Rows are ordered by hierarchical clustering (Ward linkage, Euclidean distance). Annotation strips to the right of each heatmap indicate significant differential expression in pairwise comparisons: orange, 48 hpi versus 0 hpi; sky blue, 96 hpi versus 0 hpi; green, 96 hpi versus 48 hpi; light gray, not significant. Differentially expressed genes (DEGs) were identified using thresholds of |log_2_ fold change| ≥ 1 and adjusted P value (padj) ≤ 0.05. Blue, lower relative expression; orange–vermilion, higher relative expression.

**Fig. 10.**
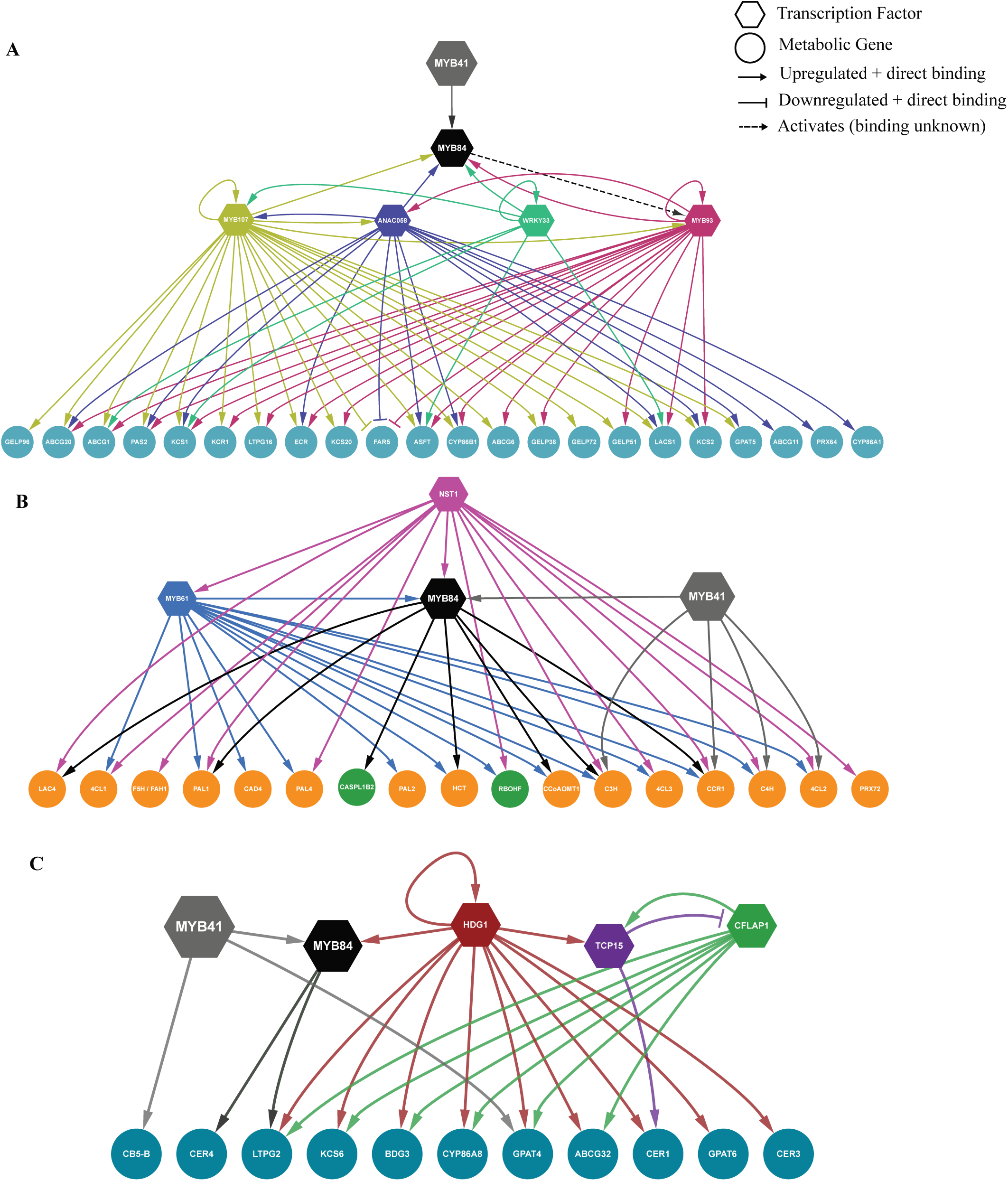
Integrative regulatory networks associated with *AtMYB41*-mediated activation of suberin, phenylpropanoid, and cuticle metabolic pathways in *N. benthamiana*. Reconstructed regulatory networks integrate differentially expressed genes (DEGs) identified following transient *AtMYB41* expression, predicted promoter-binding information from PlantTFDB, previously published DNA affinity purification sequencing (DAP-seq) datasets, and experimentally validated regulatory interactions reported in the literature. (A) Suberin-associated metabolic network. (B) Phenylpropanoid-associated metabolic network. (C) Cuticle-associated metabolic network. Hexagonal nodes represent transcription factors, whereas circular nodes represent metabolic genes. Solid arrows represent predicted direct regulatory interactions supported by promoter-binding information, whereas dashed arrows indicate literature-supported regulatory relationships for which direct binding has not been established. The previously reported MYB84–MYB93 regulatory interaction was incorporated from Xu et al. (2022). Networks were visualized using Cytoscape.

Several cutin- and wax-associated genes also exhibited increased transcript abundance at 96 hpi or between 48 and 96 hpi (Fig. 7B, C; Supplementary Table S4). Despite these transcriptional changes, cutin-associated polyester monomer levels remained comparatively unchanged throughout the time course (Fig. 2A, B). Notably, the functional distinction between cutin- and suberin-associated genes is not absolute, as some glycerol-3-phosphate acyltransferases, including *GPAT4*, *GPAT6* and *GPAT8* also have recently been shown to participate in root suberization in *Arabidopsis* (Gully *et al*., 2024). Thus, the increased expression of these genes may contribute to the broader lipid metabolic program associated with *AtMYB41*-induced suberin formation rather than indicating increased cutin deposition.

### 3.9 Integrative network analysis reconstructs metabolic modules associated with *AtMYB41*-mediated suberin formation

To integrate the transcriptomic data with predicted regulatory interactions, differentially expressed genes (DEGs), predicted *AtMYB41* promoter targets, and published DAP-seq datasets were combined using Cytoscape to reconstruct transcriptional networks associated with suberin, phenylpropanoid, and cuticle biosynthesis (Fig. 10). AtMYB41 appears to mediate activation of aliphatic suberin-associated genes indirectly via an AtMYB41-MYB84-MYB93-relay wherein MYB93 is predicted to regulate numerous metabolic genes related to very-long-chain fatty acid activation and elongation (*LACS*, *KCS, KCR,* and *ECR*), ω-hydroxylation (*CYP86B1*), polymer assembly (*ASFT*), extracellular lipid transport (*ABCG1* and *LTPG16*), and polymer assembly (*GELPs*; Fig. 10A). MYB93 also appears to exert transcriptional control over *MYB84* and *ANAC058* which, together with *MYB107* and *WRKY33*, comprise a highly interconnected regulatory module downstream of the AtMYB41-MYB84-MYB93 relay. Within this module, ANAC058 and MYB107 reciprocally regulate one another and WRKY33 positively regulates MYB107. Autoregulation of MYB107, MYB93, and WRKY33 is apparent, suggesting additional feedback interactions. Notably, all four subordinate TFs appear to bind and upregulate *MYB84*, suggesting a potential feedback mechanism within the predicted network.

Substantial regulatory redundancy was evident in the module wherein genes such as *KCS1*, *ASFT*, and *LACS1* were predicted to be directly and positively regulated by all AtMYB41–MYB84–MYB93 relay subordinate TFs (*MYB107*, *MYB93*, *ANAC058*, and *WRKY33*). The majority of the suberin metabolic genes in this analysis were predicted direct targets of at least two different TFs, yet some target specificity was evident. For example, *CYP86A1*, *ABCG11*, and *PRX64* were uniquely regulated by ANAC058 and *GELP96* and *GELP72* were regulated exclusively by MYB107. Consistent with a lack of induced 18:0 1-Alc production (Supplementary Fig. S2; Kosma *et al*., 2014), *FAR5* was the only gene from the network that was predicted to be repressed by MYB107, MYB93, and ANAC058. The complete list of putative AtMYB41 target genes identified through integration of predicted promoter binding and differential expression analyses is provided in Supplementary Table S5.

The reconstructed phenylpropanoid network (Fig. 10B) revealed a different regulatory pattern from the aliphatic suberin network, with AtMYB41 showing predicted direct interactions with several metabolic genes in addition to its connection with MYB84. In this network, AtMYB41 was predicted to regulate phenylpropanoid and lignin genes including cinnamate activation (*4CL2*), hydroxylation reactions (*C3H* and *C4H*), monolignaldehyde formation (*CCR1*), and lignin polymerization (*PRX72*). In this network, *NST1* is highly interconnected with both metabolic genes, and the two other TFs present in the network, *MYB61* and *MYB84*. *C3H* and *CCR1* are controlled by all four TFs; *C4H*, *4CL2*, and *PAL1* are controlled by three each. Gene target specificity is observed with NST1 which positively regulates *F5H/FAH1* and *PRX72*, MYB61 which controls *PAL2* and *CAD4,* and MYB84 which uniquely controls Casparian-strip-associated gene *CASPL1B2*.

AtMYB41 showed modest control over the cuticle-associated network (Fig. 10C) with predicted direct regulatory interactions involving *GPAT4*, *CB5-B*, and *MYB84*. MYB84 was also predicted to regulate *CER4* and *LTPG2*. These interactions are consistent with previously reported roles of *CER4* in primary alcohol biosynthesis and AtMYB41-associated changes in cuticular wax composition (Kosma *et al*., 2014; Rowland *et al*., 2006). The predicted *CB5-B* interaction is also consistent with its reported involvement in the *CER1-CER3*-associated alkane biosynthetic machinery (Bernard *et al*., 2012; Pascal *et al*., 2019). *GPAT4* has also been implicated in root suberization (Gully *et al*., 2024; Zhang *et al*., 2024). The reconstructed networks suggest that AtMYB41 regulates aliphatic suberin-associated metabolism primarily through a downstream MYB84–MYB93 regulatory relay, whereas phenylpropanoid-associated metabolism involves more direct predicted interactions between AtMYB41 and metabolic genes (Fig. 10A, B).

### 3.10 Integrative transcription factor network analysis reveals a hierarchical regulatory framework associated with *AtMYB41*-mediated suberin formation

To further resolve the regulatory architecture underlying AtMYB41-induced suberin formation, TF interaction networks were reconstructed by integrating differentially expressed TFs with predicted promoter binding and published DAP-seq datasets (Fig. 11). Within the reconstructed network, AtMYB41 was connected to the wider regulatory cascade through a single predicted interaction, promoter binding and transcriptional activation of MYB84, followed by the previously reported MYB84–MYB93 interaction, forming an AtMYB41-MYB84-MYB93 relay (Xu *et al*., 2022). Consistent with the pathway-level networks (Fig. 10), *MYB84* emerged as the principal convergence point of this network, receiving predicted input from TFs of suberin, phenylpropanoid/lignin, and cuticle-associated metabolic modules (NST1, MYB61, MYB93, ANAC058, MYB107, WRKY33, and HDG1).

**Fig. 11.**
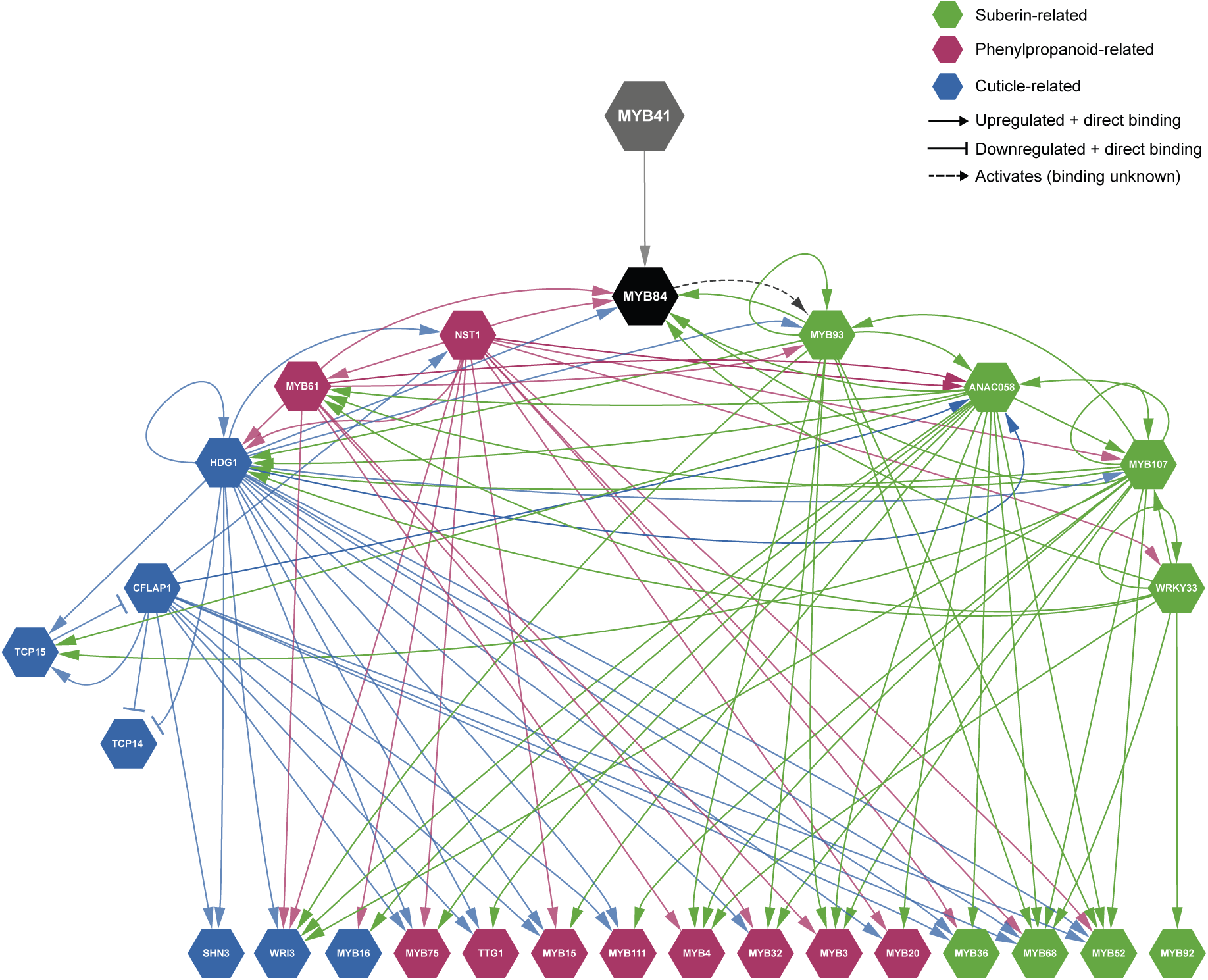
Inferred transcription factor regulatory network activated following transient expression of *AtMYB41* in *N. benthamiana* leaves. The network integrates differentially expressed transcription factors identified from the transcriptome time course with predicted promoter-binding information from PlantTFDB and previously published DNA affinity purification sequencing (DAP-seq) datasets. Nodes are grouped according to their reported association with suberin, phenylpropanoid, or cuticle biosynthesis. Green nodes indicate suberin-related, magenta nodes indicate phenylpropanoid-related, and blue nodes indicate cuticle-related transcription factors. Solid arrows represent predicted direct regulatory interactions supported by promoter-binding information, whereas dashed arrows indicate literature-supported regulatory relationships for which direct binding has not been established. The MYB84–MYB93 regulatory relationship was incorporated from Xu et al. (2022). The network represents inferred regulatory interactions and provides a framework for understanding the hierarchical transcriptional programs associated with *AtMYB41*-mediated lipid barrier formation.

The suberin-associated module contained several established regulators of suberin deposition; *MYB93*, *ANAC058*, and *MYB107* formed part of the cross-regulated core of the network, whereas *MYB92* was positioned downstream as a predicted target of WRKY*33* (Fig. 11). These hypothesized interactions are consistent with previous reports identifying these TFs as regulators of developmental and stress-induced suberization (Kosma *et al*., 2014; Lashbrooke *et al*., 2016). The phenylpropanoid-associated module comprised NST1 and MYB61, with *MYB15* among their predicted targets. The cuticle-associated module centered on HDG1, CFLAP1, and the TCP TFs, with *SHN3* and *WRI3* among their predicted targets. *HDG1* received convergent input from suberin- and phenylpropanoid-associated TFs (NST1, MYB61, MYB93, ANAC058, MYB107, and WRKY33), indicating regulatory connections between the modules. Notably, the three modules were extensively cross-wired rather than self-contained; NST1 was predicted to activate suberin- and cuticle-associated TFs in addition to phenylpropanoid-related TFs, and MYB93, ANAC058, and MYB107 reciprocally targeted *MYB61* and *HDG1*. Autoregulatory loops on *HDG1*, *MYB107*, *MYB93*, and *WRKY33* were also identified within the predicted network. An additional 16 differentially expressed TFs, including *SHN3*, *WRI3*, *TTG1*, *MYB75*, the phenylpropanoid repressors *MYB3*, *MYB4*, and *MYB32*, cuticle-associated *TCP14*, and the Casparian strip-related *MYB36*, were positioned as predicted targets of the core regulators. Because promoter-binding data are not available for these TFs, their own regulatory targets could not be assessed; their peripheral position in the network therefore reflects the limits of current binding datasets rather than evidence that they act as terminal effectors. A limited number of predicted negative regulatory interactions were identified within the cuticle module (HDG1 and CFLAP1 ⊣ TCP14; TCP15 ⊣ CFLAP1). Although *TCP14* and *TCP15* have been implicated in cutin biosynthesis (Camoirano *et al*., 2020), the functional overlap between cutin- and suberin-associated pathways suggests that these interactions may reflect broader regulation of lipid barrier formation (Gully *et al*., 2024). The reconstructed TF network identifies a hierarchical AtMYB41–MYB84–MYB93 relay connected to interrelated suberin- and phenylpropanoid-associated regulatory modules (Fig. 11).

## Discussion

The ability of AtMYB41 to induce ectopic suberin deposition has been recognized for more than a decade (Kosma *et al*., 2014), yet the sequence of events linking transcriptional activation to suberin polymer assembly has remained largely undefined. Using a synchronized transient-expression system in *N. benthamiana*, we followed these events from the onset of *AtMYB41* expression through transcriptional reprogramming, metabolite accumulation, and the appearance of suberin lamellae. This temporal analysis revealed an early transcriptional response of phenylpropanoid-associated genes, followed by the accumulation of aromatic wall-associated material and aliphatic polyester monomers at 72 hpi, whereas many aliphatic suberin biosynthetic genes reached their highest relative expression at 96 hpi and well-defined lamellae developed at later stages. The earlier activation of phenylpropanoid-associated genes is consistent with previous models of suberization in which phenolic deposition precedes the development of the aliphatic domain (Esfandiari *et al*., 2026; Lulai and Corsini, 1998; Woolfson *et al*., 2022; Woolfson *et al*., 2023; Yang and Bernards, 2006). The analysis also revealed soluble esterified suberin-associated lipids, a potential intermediate pool whose molecular identities and role in suberin assembly remain unresolved. *AtMYB41* expression preferentially promoted the accumulation of suberin-associated polyester monomers, whereas cutin-associated monomers remained largely unchanged, pointing to selective activation of the suberin biosynthetic program rather than a general stimulation of lipid polyester metabolism.

The sequence observed here also fits with current models of suberin assembly, which place aromatic and aliphatic components within a structurally integrated polymer (Bernards, 2002; Graça *et al*., 2015; Serra and Geldner, 2022). Ferulate is thought to contribute to this linkage through esterification reactions mediated by enzymes such as ASFT, thereby connecting the phenolic and aliphatic domains of suberin (Graça *et al*., 2015; Molina *et al*., 2009). In our system, phenylpropanoid-associated transcription became prominent before many canonical aliphatic suberin biosynthetic genes reached their highest abundance. The earlier transcriptional response of phenylpropanoid-associated genes is consistent with existing models of sequential suberin deposition. However, increases in both aromatic wall-associated material and aliphatic polyester monomers were first detected at 72 hpi, precluding direct resolution of the relative timing of their deposition.

Mechanistically, MYB TFs are thought to regulate coordinated biosynthetic modules required for suberin deposition rather than individual enzymes. These modules include genes involved in fatty acid elongation, acyl chain oxidation, glycerolipid assembly, fatty alcohol biosynthesis, lipid export, and extracellular polymer assembly (Kosma *et al*., 2014; Lashbrooke *et al*., 2016; Shukla *et al*., 2021). The temporal transcriptomic patterns observed here are consistent with this modular regulatory framework, with phenylpropanoid-associated genes showing earlier transcriptional responses than many aliphatic suberin biosynthetic genes. Transient expression in *N. benthamiana* has previously been used to investigate transcriptional regulation of suberin biosynthesis, including functional characterization of the apple TFs *MdMYB93* and *MdMYB68* (Legay *et al*., 2016; Xu *et al*., 2023). By incorporating temporally resolved transcriptomic, metabolomic, and ultrastructural analyses, the present study extends these observations by resolving the timing of transcriptional responses, polyester accumulation, and lamellar development following AtMYB41 expression.

One intriguing finding of this study is the detection of solvent-soluble esterified suberin-associated lipid components during *AtMYB41*-induced ectopic suberin formation. The recovery of these compounds only after transmethylation indicates that the soluble pool contained esterified lipid species rather than appreciable amounts of free monomers. Since suberin-associated monomers are synthesized and modified largely at the endoplasmic reticulum before export to the apoplast, these soluble esterified lipids could represent intermediates in suberin precursor biosynthesis or transport. The constituent monomers closely matched those recovered from the depolymerized polyester fraction, although their intact molecular structures and relationships to the deposited polyester remain unresolved. Related observations have been reported in suberizing *Arabidopsis* roots, where total lipid extracts contain only trace amounts of classical suberin monomers apart from characteristic suberin-associated waxes such as alkyl hydroxycinnamates (Delude *et al*., 2016; Li *et al*., 2007). Future characterization of the intact lipid species and their temporal accumulation will be needed to determine whether they function as suberin precursors or transport intermediates.

Our previous study suggested that AtMYB41 promotes deposition of suberin-associated polyphenolics and/or lignin during ectopic suberization (Kosma *et al*., 2014). Here, we extend those observations by resolving the temporal dynamics of aromatic wall-associated material accumulation using complementary acetyl bromide soluble lignin (ABSL) and thioacidolysis analyses. *AtMYB41*-expressing leaves showed a progressive increase in ABSL beginning at 72 hpi, whereas thioacidolysis detected only modest increases in guaiacyl (G) monomers at later stages of the time course and no substantial changes in syringyl (S) monomers. Given the specificity of thioacidolysis for β-O-4 linkages, the observed increase in ABSL without a corresponding increase in thioacidolysis-released lignin-derived monomers suggests that the additional aromatic material is relatively depleted in β-O-4-linked lignin units, consistent with the deposition of suberin-associated polyphenolics rather than canonical β-O-4-rich lignin.

The preferential accumulation of guaiacyl (G)-derived monomers provides additional insight into the nature of the aromatic wall-associated fraction induced by AtMYB41. Hydroxyphenyl (H) monomers were not detected, and coumarate, which was detected following transmethylation, also showed little change throughout the experiment. In contrast, ferulate accumulated markedly during polyester deposition. Because ferulate and G-type monolignols arise from a common branch of the phenylpropanoid pathway, their coordinated accumulation provides independent biochemical evidence for preferential activation of this branch following transient *AtMYB41* expression. This interpretation is further supported by the predicted direct regulatory interactions between AtMYB41 and the phenylpropanoid-associated genes *C3H* and *C4H* (Fig. 10B).

The integrative network analyses presented herein provide insight into how AtMYB41 may coordinate suberin deposition through a hierarchical transcriptional architecture rather than through regulation of individual metabolic pathway genes. The reconstructed metabolic networks place AtMYB41 at the intersection of suberin and phenylpropanoid metabolism, highlighting its potential to coordinate multiple functional modules involved in suberin formation. In the reconstructed suberin network, AtMYB41 was connected to aliphatic suberin-associated genes primarily through a predicted MYB84–MYB93 regulatory relay, whereas the phenylpropanoid network included predicted direct interactions between AtMYB41 and metabolic genes (Fig. 10A, B). The broader TF network further suggested additional downstream regulatory relationships involving ANAC058 and MYB107 (Fig. 11). Because these regulatory relationships were inferred through integration of differential expression, predicted promoter binding, and published DAP-seq datasets, experimental validation will be required to distinguish direct AtMYB41 targets from indirect downstream responses.

The transcriptomic, metabolomic, ultrastructural, and network analyses demonstrate that transient expression of *AtMYB41* in *N. benthamiana* provides a synchronized system for examining ectopic suberin formation from gene activation through polymer assembly. These analyses reveal distinct temporal patterns of phenylpropanoid and aliphatic suberin metabolism and suggest a hierarchical transcriptional network associated with suberin formation. Important questions remain concerning precursor transport, the identity and fate of the soluble esterified lipid pool, intermediate assembly states, and the organization of the mature polymer. The synchronized nature of this system should facilitate future studies using stable isotope or radiolabeling, biochemical perturbation, and targeted genetic approaches to resolve precursor flux, lipid trafficking, and polymer assembly.

## Supplementary Data

**Supplementary Fig. S1**. Temporal accumulation of major classes of leaf polyester monomers during *AtMYB41*-induced ectopic suberin formation in *N. benthamiana* at 48, 72, 96, 120, and 144 h post-infiltration.

**Supplementary Fig. S2.** Temporal changes in individual leaf polyester monomers following transient expression of *AtMYB41* in *N. benthamiana* at 48, 72, 96, 120, and 144 h post-infiltration.

**Supplementary Table S1.** Primer sequences used for semi-quantitative RT-PCR analysis of endogenous *N. benthamiana* suberin-associated genes.

**Supplementary Table S2.** RNA-seq read counts for the *AtMYB41* transgene and vector-associated sequences detected in transiently transformed *N. benthamiana* leaves.

**Supplementary Table S3.** Differentially expressed genes identified during *AtMYB41*-induced suberin formation in *N. benthamiana*.

**Supplementary Table S4.** Differentially expressed putative *AtMYB41* target genes associated with suberin, phenylpropanoid, and cuticle biosynthetic pathways identified across transcriptomic comparisons.

**Supplementary Table S5.** Putative *AtMYB41* target genes identified by integrating differential expression analysis with predicted MYB-binding motifs at 48 and 96 h post-infiltration.

## Acknowledgements

We thank Deepro Chowdhury and Bradley Laflamme (Carleton University) for generating preliminary time-course data needed to initiate this study. We thank Keith Hubbard (Agriculture and Agri-Food Canada) for performing the transmission electron microscopy on fixed leaf tissue samples.

## Author contributions

VKRV and AK contributed equally to this work. DKK, OR, and PS conceived and designed the study. VKRV, AK, JM, JJ, and PS performed the experiments and acquired the data. RT and JP performed the transcriptome alignment and differential expression and network bioinformatics analyses. VKRV, AK, and DKK analyzed and interpreted the data. DKK, OR, and PS supervised the work and acquired funding. AK, VKRV, and DKK wrote the manuscript with input from all authors. All authors read and approved the final manuscript.

## Data availability

The raw RNA-sequencing reads generated in this study have been deposited in the NCBI Sequence Read Archive under BioProject accession PRJNA1572418. Processed differential expression data are provided in the supplementary tables. All other data supporting the findings of this study are available within the article and its supplementary files, or from the corresponding authors upon reasonable request.

